# 3Fmol: Force-Field-Fueled Molecular Language for Pocket-Conditioned 3D Ligand Generation

**DOI:** 10.64898/2026.12.27.776721

**Authors:** Le Li, Sicheng Wen, Yue Qian

## Abstract

Structure-based molecular generation can enable ligand design directly within protein binding pockets, but existing models often face trade-offs between chemical validity, three-dimensional plausibility, pocket compatibility, and molecular diversity. Here, we present 3Fmol, a pocket-conditioned autoregressive model for 3D molecular generation that incorporates force-field information directly into molecular language modeling. 3Fmol introduces 3F-SMILES, which combines Kekulé SMILES, GAFF2 atom types, and structural pointers to represent chemical identity, molecular topology, local force-field environments, and inter-fragment connectivity. Across 39 targets spanning diverse protein families, 3Fmol achieved the highest mean QED (0.66) and the highest PoseBusters pass rate (94.5%). Overall, 72.0% of 3Fmol-generated molecules passed the combined Stage 1 criteria of QED, synthetic accessibility, and molecular geometric validity, compared with 25.1–48.9% for the evaluated baselines. In structure-based evaluation, 50.7% and 29.3% of 3Fmol-generated molecules achieved min-in-place docking scores below −4 and −6 kcal/mol, respectively, representing the highest passing fractions among the evaluated methods. 3Fmol also produced the largest proportion of low-strain candidates after sequential filtering. These results indicate that 3Fmol can improve the yield of chemically reasonable, geometrically valid, and pocket-compatible molecules without relying solely on structurally simple candidates. By integrating molecular language modeling with force-field 3Fmol benefits de novo molecular exploration and structure-guided ligand design.

## 1. Introduction

Structure-based drug design (SBDD) aims to design ligands by directly exploiting the three-dimensional structure of a biological target. Compared with purely ligand-based approaches, this strategy is particularly valuable when known active compounds are limited, when new chemotypes are desired, or when ligand design needs to account for the shape, electrostatics, and interaction pattern of a binding pocket ^1^. In this context, de novo molecular generation can explore chemical space beyond predefined screening libraries by proposing candidates tailored to the target pocket ^2,3^. Molecular generative models have therefore become increasingly important for de novo drug design, lead optimization, and structure-based molecular discovery ^2,4^. Early molecular generative approaches commonly represented molecules as SMILES strings or two-dimensional molecular graphs, as exemplified by REINVENT ^5^, JT-VAE ^6^, GCPN ^7^, and GraphAF ^8^. These methods advanced the generation of chemically valid and diverse compounds but generally did not directly generate ligand poses conditioned on three-dimensional protein pockets. Subsequent developments extended molecular generation to three-dimensional, pocket-conditioned settings through several generative paradigms, including autoregressive approaches such as Pocket2Mol ^9^, Lingo3DMol ^10^, and PocketFlow ^11^; diffusion-based approaches such as TargetDiff ^12^, DecompDiff ^13^, AnewOmni ^14^, and PocketXMol ^3^; flow-matching approaches such as FLOWR ^15^; and Bayesian flow networks such as MolCRAFT ^16^.

Despite recent advances, pocket-conditioned generative models still struggle to consistently produce physically realistic 3D molecular conformations. These models typically learn molecular geometry from structural examples, relying on the training data to implicitly convey the physical constraints governing atomic arrangements. The quality and coverage of these examples therefore determine how effectively a model can learn chemically appropriate bond lengths, bond angles, torsional preferences and nonbonded interactions. However, although the Protein Data Bank (PDB) contains a large number of deposited structures, only a limited subset comprises high-quality protein-ligand crystal complexes suitable for model development. This restricted structural coverage makes it difficult to learn transferable geometric constraints across diverse chemical environments. To expand the available training data, synthetic protein-ligand complexes generated through approaches such as cross-docking^17^ and protein–ligand co-folding ^18^ have increasingly been incorporated into pre-training datasets. Although these strategies broaden structural coverage, their value for learning molecular geometry depends on the accuracy and physical plausibility of the generated structures. Expanding dataset size alone therefore does not necessarily provide a more reliable physical learning signal.

Recent models such as AnewOmni and Lingo3DMol further demonstrate how expanding the scale and diversity of training data can improve structural learning. AnewOmni incorporates multimodal structural data, including protein–ligand, protein–peptide, and protein–protein complexes. Although these modalities have distinct structural characteristics, they share recurring molecular building blocks and local geometric constraints. Modeling these shared features enables geometric information to be transferred across modalities, extending learning beyond the structural space covered by protein–ligand complexes alone ^14^. Lingo3DMol instead uses large-scale pre-training on synthetically perturbed molecular structures, learning to recover their original conformations before fine-tuning on experimentally determined crystal structures ^10^. This reconstruction task helps the model learn local geometric regularities, including bond lengths, bond angles, and dihedral relationships. Nevertheless, the physical constraints underlying these geometries remain largely implicit in the training examples, motivating complementary approaches that incorporate chemically specific physical priors directly into molecular representations and generation.

To this end, we introduce 3Fmol, an autoregressive molecular generative model that incorporates chemical and geometric information derived from the General AMBER Force Field 2 (GAFF2). GAFF2 defines chemically specific atom types and associated bond, angle, and dihedral parameters across diverse chemical environments. By integrating GAFF2 atom typing with Kekulé SMILES, 3Fmol makes distinctions between these chemical environments explicit within its molecular representation, connecting molecular connectivity with force-field descriptions of local geometry. This representation enriches conventional elemental information with force-field-derived local chemical environments, allowing the model to distinguish atom hybridization, aromaticity, functional-group context, and chemically distinct atom types, while implicitly encoding constraints on valence, functional-group composition, conjugation, and permissible connectivity between different chemical environments. Additionally, it introduces a force-field-guided sampling strategy that uses GAFF2 bond and angle constraints to dynamically regulate atom-type probabilities during generation, suppressing physically incompatible choices and mitigating error accumulation in autoregressive decoding. Finally, it adopts relative coordinate prediction, where newly generated atomic positions are defined with respect to previously generated atoms. This formulation reduces unnecessary variation in the learning target, stabilizes model optimization, and facilitates more consistent reconstruction of local molecular geometry. By integrating transferable force-field priors throughout the generative process, 3Fmol aims to enable more chemically valid, physically plausible, and reliable 3D molecular generation for structure-based drug discovery.

## 2. Materials and methods

### 2.1 Data preprocessing

For pretraining, molecules were collected from Enamine ^19^, ZINC ^20^, and ChEMBL ^21^ and processed using RDKit-2025. Molecular weight, calculated logP, hydrogen-bond donor and acceptor counts, and the number of rotatable bonds were calculated for each compound. Ring systems were identified using RDKit and an in-house ring-topology analysis. Molecules without rings were removed, and compounds containing rings of eight or more atoms were excluded. Additional topology filters were applied to remove bridged ring systems and restrict highly fused polycyclic structures. The remaining molecules were required to have molecular weight >250 Da, fewer than 10 rotatable bonds, calculated logP <10, fewer than 6 hydrogen-bond donors, and fewer than 15 hydrogen-bond acceptors. These filters were used to retain structurally diverse, drug-like molecules while excluding very small compounds and highly complex ring architectures that may have high synthetic accessibility scores. The remaining compounds were processed with Schrödinger Phase to generate 3D conformations.

For fine-tuning, 37,622 protein–ligand complexes were collected from PDB using permissive criteria that allowed ligands with no more than 20 rotatable bonds in total and no more than five consecutive rotatable bonds. In addition, complexes containing ligands with bridged or fused rings were also retained, whereas those containing unsuitable or non-relevant molecules were excluded. For example, common buffer components, crystallization additives, and other non-ligand small molecules were removed to avoid introducing spurious interaction patterns during model training. Each retained protein–ligand complex was subsequently prepared using Schrödinger 2025. The preparation procedure included assignment of bond orders, addition of missing hydrogen atoms, correction of protonation and tautomeric states where applicable, optimization of the hydrogen-bonding network, and restrained structural minimization. Ligand structures were standardized simultaneously to ensure chemically consistent atom typing and geometry across the pretraining dataset. The prepared complexes were then used to construct the protein-pocket and ligand representations required for model pretraining.

### 2.2 Construction of 3F-SMILES

A central concept of 3Fmol is the construction of the force-field-augmented molecular language, 3F-SMILES. As shown in Figure 1A, it combines three aligned information streams, including Kekulé SMILES, force-field types for each atom to describe the local molecular-mechanics environment, and structural pointers that maintain correspondence between sequence elements and molecular atoms.

**Figure 1.**
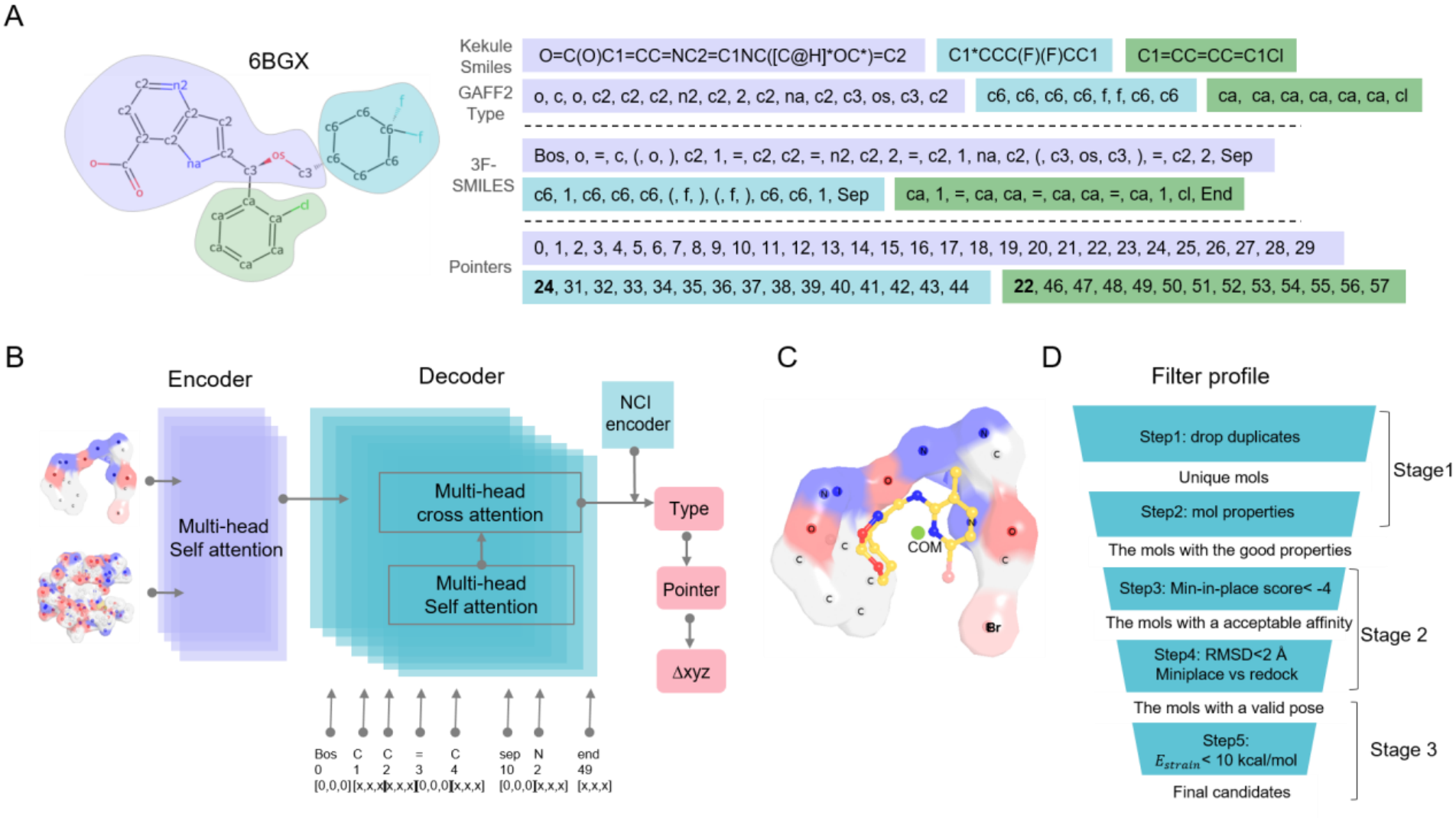
Overview of model architechture and evaluation process. A, Construction of the force-field-augmented molecular language (3F-SMILES). Ligands are assigned GAFF2 atom types and partitioned into ring-prioritized fragments. Each fragment is encoded as Kekulé SMILES, with atom symbols replaced by force-field types to form 3F-SMILES and pointers. Pointers encode inter-fragment connections, jointly representing chemical syntax, local mechanics, and molecular topology. B, Architecture of the force-field-augmented molecular generator. Pocket atoms are encoded from chemical and structural features using multi-head self-attention. A pocket-conditioned autoregressive decoder processes the evolving 3F-SMILES sequence through masked self-attention and cross-attention to the pocket representation. An interaction-aware module integrates non-covalent interaction features, and output heads jointly predict the next atom type, structural pointer, and relative coordinate displacement (Δx, Δy, Δz). C, Generation of synthetic pseudo pockets. D, Sequential evaluation workflow for generated molecules. Duplicate molecules were first removed, followed by intrinsic quality filtering based on QED, SAS, and PoseBusters fast-mol validity checks. Surviving molecules were evaluated by minimization-in-place docking (score < −4 kcal/mol), and pose consistency was assessed by redocking (RMSD < 2 Å). Candidates passing both structure-based criteria were evaluated for ligand strain energy to obtain the final candidate set.

To construct the 3F-SMILES representation, GAFF2 atom types were first assigned to all ligand atoms using AmberTools22. Molecules were then decomposed into fragments using a ring-prioritized segmentation strategy, with aliphatic chains containing fewer than three atoms merged into one of their connected ring fragments. For each fragment, RDKit was used to generate a Kekulé SMILES representation, which also defined the autoregressive generation order within the fragment. Element symbols in the Kekulé SMILES were subsequently replaced by the corresponding GAFF2 atom types, while tokens required to preserve ring closure and branching relationships, such as ring indices and parentheses, were retained. Additionally, the original representations of double, aromatic, and triple bonds were also retained. However, chiral representations were removed since 3D coordinates determined molecular chirality. Other non-essential SMILES symbols were removed, and special tokens including BOS, END, and SEP were introduced.

Because 3Fmol predicts the coordinates of an atom relative to its root atom, the model must explicitly identify the structural reference for each generated atom. Within a fragment, this relationship can be recovered directly from the 3F-SMILES token and generation order. However, inter-fragment connections are not fully specified by the local fragment sequence, and a pointer feature was therefore introduced to encode these relationships. For an atom token that connects to a previously generated fragment, the pointer stores the index of the corresponding root atom in that fragment; otherwise, the pointer is assigned to the atom itself ^22^. For spatial modeling, the protein–ligand complex coordinates were discretized onto a 240 × 240 × 240 grid at a resolution of 0.1 Å, followed by a scaling factor of 10 to obtain a unified discrete representation of the three-dimensional generation space. Furthermore, force-field information is introduced directly into the molecular language; physically relevant atom typing is thus available throughout the entire generative process. 3Fmol therefore formulates structure-based molecular generation as a joint learning problem over chemical syntax, molecular topology, force-field identity, protein-pocket context, and 3D geometry, with 3F-SMILES serving as the interface that connects molecular language modeling with force-field-informed physicochemical information.

### 2.3 Model architecture

As shown in Figure 1B, the model consists of a pocket encoder, a pocket-conditioned molecular decoder, and interaction-aware output heads for sequential generation of molecular structure and geometry. Given a protein binding site, the model first encodes the local pocket environment and subsequently generates the ligand autoregressively, with each generation step conditioned on both the previously generated molecular context and the surrounding protein environment. Molecular identity, structural connectivity, and 3D geometry are predicted jointly, allowing chemical structure and spatial placement to evolve in a coordinated manner during generation. The binding pocket is represented at the atom level using chemical and structural descriptors, including atom type, residue identity, atom element, and coordinates. These features are projected into a common latent space and processed using multi-head self-attention (6 layers), enabling each pocket atom to aggregate information from other atoms in the binding environment. The resulting pocket embeddings provide a representation of the local chemical environment that is subsequently accessed by the molecular decoder through cross-attention. Encoder input follows eqn (1) and transformer bias satisfies eqn (2).

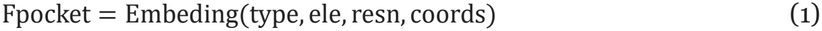

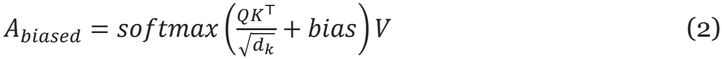

The molecular decoder operates on the evolving 3F-SMILES representation using causal masked multi-head self-attention, such that prediction at each step depends only on the molecular structure generated previously. Pocket–molecule cross-attention then integrates the encoded binding-site environment with the current ligand representation, allowing generation to adapt dynamically to the local pocket context. At each autoregressive step, the model predicts the next molecular type, the corresponding structural pointer, and the relative three-dimensional displacement Δr = (Δx, Δy, Δz). The pointer establishes the structural reference required for extending the molecular graph, whereas the displacement specifies the spatial position of the newly generated atom relative to the selected reference.

The first generation step is a special case, because no preceding ligand structure is yet available to provide a geometric reference. To provide explicit spatial guidance during initialization, we introduced a non-covalent interaction (NCI) encoder that represents pocket atoms interacting with the selected ligand growth point. Their element types and three-dimensional coordinates are embedded to obtain an interaction-context representation in eqn (3) and eqn (4),

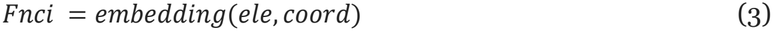

which is concatenated with the decoder representation of the initial ligand token and transformed through a multilayer perceptron,

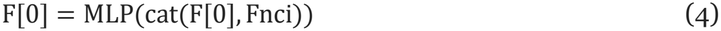

Once the initial atom has been placed, generation proceeds through the standard autoregressive process described above, with the evolving ligand representation continuously conditioned on the encoded pocket environment. Generation continues until a termination token is produced, yielding a complete molecular graph together with its three-dimensional coordinates. Furthermore, the internal 3D coordinates of the first four tokens in each fragment were used as restraints during fragment generation.

### 2.4 Training strategy

3Fmol was trained in two stages, consisting of pretraining and fine-tuning. During pretraining, pseudo pocket–ligand pairs were constructed from individual ligand structures to expose the model to diverse local spatial environments before training on experimentally determined protein–ligand complexes.

For each molecule as shown in Figure 1C, atoms were displaced outward from the center of mass (COM), with displacement distances uniformly sampled between 2 and 4 Å. After spatial perturbation, 10% of the atoms were randomly removed, and 40% of the remaining atoms were randomly mutated to C, N, or O atom types. The resulting perturbed structures were treated as pseudo-pockets paired with the original ligand, providing synthetic pocket–ligand training examples with controlled geometric and chemical variation. To further increase the diversity of autoregressive generation trajectories, four atoms located in different molecular fragments were selected as alternative initial growth points for each ligand. This results in a total of approximately 13 million training samples. The model was pretrained for 50 epochs on this augmented dataset.

Fine-tuning was subsequently performed using high-quality experimentally determined protein–ligand complex structures. The non-covalent interactions were identified, including hydrogen bonds, salt bridges, π–π interactions, cation–π interactions, hydrophobic interactions, and halogen bonds. For each complex, up to five ligand atoms participating in these interactions were randomly selected as alternative generation starting points. To improve robustness to molecular orientation, each training complex was further augmented by systematic rotations around the Cartesian axes at 30° intervals. Because the current architecture does not enforce exact rotational equivariance, this augmentation exposes the model to multiple orientations of the same protein–ligand configuration and thereby reduces sensitivity to the choice of coordinate frame. Translational equivalence was alleviated directly through centralizing molecules and predicting the relative displacement of each newly generated atom with respect to its structural reference atom. Fine-tuning was performed for an additional 50 epochs. Training loss was designed to supervise the prediction of token type, pointer, displacement of 3D coordinates and dihedral angle. Although GAFF2 provides comprehensive bond and angle information, it represents a dihedral angle using the generic pattern X-C-C-X, where X denotes any atom. The loss of dihedral angle was thus added to the total loss as expressed in eqn (5)

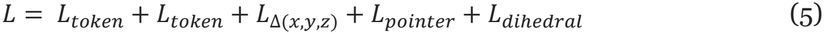

### 2.5 Model evaluation

For systematic evaluation across diverse protein families, we categorized the DUD-E targets into major protein classes, including enzymes, GPCRs, hydrolases, ion channels, kinases, nuclear receptors, oxidoreductases, proteases, transcription-related proteins, and transferases. Four targets were randomly selected from each class, while all available targets were retained for classes containing fewer than four proteins, resulting in a benchmark set of 39 targets. To minimize potential data leakage between training and evaluation, MMseqs2 was used to calculate protein sequence identity between each benchmark target and all proteins represented in the training set. Training complexes containing proteins with greater than 30% sequence identity to any benchmark target were excluded, resulting in the removal of 8,613 protein structures. This sequence-based filtering was performed before model training to provide a stringent assessment of generalization to previously unseen protein targets. We compared 3Fmol with four representative pocket-conditioned 3D molecular generative models, including AnewOmni, MolCraft, Lingo3DMol, and PocketFlow. Each model generated 1000 molecules per target with pose-processing filters disabled. During generation, PocketFlow could only generate molecules for 33 out of 39 targets, as the remaining six targets (1QW6, 1R9O, 2HV5, 3NXO, 1SYN and 2H7L) contained substrates that PocketFlow could not process. All models were evaluated using the same sequential evaluation pipeline in Figure 1D, without applying any model-specific, predefined, or customized molecular filters.

Following molecular generation, duplicate structures were removed, and the remaining molecules were subjected to a sequential quality-control and structure-based evaluation workflow. Intrinsic molecular quality and geometric validity were first assessed using QED, synthetic accessibility score (SAS), and PoseBusters ^23^. PoseBusters was applied using the fast-mol setting, which performs 11 molecule-intrinsic geometric checks primarily related to bond lengths, bond angles, and local molecular geometry, without evaluating protein–ligand interactions or ligand internal energy. For each target, molecules with QED > 0.3, SAS < 5, and successful completion of all PoseBusters fast-mol checks were retained for subsequent evaluation. Molecules passing this initial filtering stage were then evaluated for compatibility with the corresponding protein binding pocket using Schrödinger. Min-in-place docking and redocking were performed as two complementary structure-based assessments. For minimization in place, docking scores were summarized using three progressively stringent thresholds (< −4, < −6, and < −8 kcal/mol), and the number of molecules satisfying each threshold was recorded for each target. Redocking was additionally evaluated using the agreement between the generated and re-docked poses, with an RMSD < 2 Å considered indicative of successful pose recovery. For each target, molecules that achieved a min-in-place docking score < −4 kcal/mol and an RMSD < 2 Å in re-docking were retained for further energetic evaluation. Ligand strain energy was then calculated using Schrödinger for these filtered molecules to assess the energetic plausibility of the predicted bound conformations.

## 3. Results and discussion

### 3.1 Overall model performance

To evaluate overall model performance, we first compared the quality of molecules generated by 3Fmol with that of those produced by four representative pocket-conditioned 3D molecular generation models, including Lingo3Dmol (abbr. 3Dmol), AnewOmni (abbr. Anew), MolCraft (abbr. MC), and PocketFlow (abbr. PF). All models were evaluated using the same sequential workflow without model-specific post-generation filters. The evaluation progressively assessed molecular quality and geometric validity, followed by compatibility with the target pocket and fidelity of the generated binding pose. As summarized in Table 1, 3Fmol showed favorable performance across molecular-quality, geometric-validity, and pocket-compatibility evaluations.

**Table 1.** Overall comparison of molecular quality, geometric validity, pocket compatibility, and pose fidelity across 3Fmol and representative pocket-conditioned 3D molecular generation models.

| Evaluation stage | Evaluation criteria | 3Fmol | Lingo3Dmol | AnewOmni | Molcraft | PocketFlow |
|---|---|---|---|---|---|---|
| Molecular quality and geometry | QED | 0.66 | 0.53 | 0.55 | 0.53 | 0.57 |
|  | SAS | 3.01 | 3.43 | 3.80 | 4.19 | 2.61 |
|  | MW | 320 | 367 | 358 | 383 | 262 |
| PoseBusters pass rate (%) | - | **94.5** | 58.4 | 69.7 | 75.8 | 70.2 |
| Stage 1 pass rate (%)<sup>1</sup> | - | **72.0** | 25.1 | 48.9 | 37.9 | 30.4 |
| Pocket compatibility and pose fidelity | Min-in-place < -4 (%) | **50.7** | 21.8 | 37.1 | 30.8 | 20.9 |
|  | Min-in-place < -6 (%) | **29.3** | 16.7 | 22.1 | 23.6 | 10.1 |
|  | Min-in-place < -8 (%) | 9.80 | 7.50 | 7.80 | 13.3 | 1.70 |
| Stage 2 pass rate<sup>2</sup> | - | 13.8 | 7.60 | 20.6 | 19.4 | 3.80 |
| Stage 3 pass rate<sup>3</sup> | - | **10.3** | 6.90 | 7.20 | 8.90 | 2.20 |

<sup>1</sup> Pass rate criteria for stage 1: QED > 0.3, SAS < 5 and successful completion of all PoseBusters fast-mol checks.
<sup>2</sup> Pass rate criteria for stage 2: min-in-place docking score < −4 kcal/mol and re-docking RMSD < 2 Å
<sup>3</sup> Pass rate criteria for stage 3: *E<sub>strain</sub>* < 10 *kcal/mol*

3Fmol-generated molecules achieved the highest mean QED (0.66) and the highest PoseBusters pass rate (94.5%), with a favorable synthetic accessibility score (SAS = 3.01). Consequently, 72.0% of 3Fmol-generated molecules passed the Stage 1 criteria, compared with 25.1% for Lingo3DMol, 48.9% for AnewOmni, 37.9% for MolCraft, and 30.4% for PocketFlow. 3Fmol also achieved the highest passing fractions at min-in-place docking thresholds of −4 and −6, with 50.7% and 29.3% of molecules meeting these criteria, respectively. At the stricter −8 threshold, MolCraft showed the highest fraction (13.3%), followed by 3Fmol (9.8%). After the Stage 2 pose-fidelity filter, 3Fmol retained 13.8% of generated molecules. 3Fmol further showed the highest proportion of low-strain candidates at *E_strain_* < 10 kcal/mol (10.3%) and *E_strain_* < 5 kcal/mol (6.4%) at stage 3. Overall, 3Fmol retained a substantial proportion of chemically valid, pocket-compatible, and energetically plausible molecules throughout the sequential evaluation workflow.

### 3.2 Physicochemical properties, structural complexity, and geometric validity

Following the global comparison between models, we next examined the distributions of generated molecules and the individual structural criteria underlying the aggregate evaluation metrics (Figure 2).

3Fmol generated molecules with a molecular-weight distribution broadly comparable to those from Lingo3DMol, AnewOmni, and MolCraft, as shown in Figure S1. In contrast, PocketFlow showed a clear preference for smaller molecules, consistent with its lower mean molecular weight in Table 1. Differences were also apparent in lipophilicity. 3Fmol occupied a logP range similar to AnewOmni and MolCraft, whereas Lingo3DMol and PocketFlow were shifted toward lower logP values. Thus, the favorable physicochemical profile of 3Fmol was achieved without a strong bias toward either unusually small or highly hydrophilic molecules.

The models also differed substantially in ring complexity. 3Fmol generated a broad distribution of structures with a moderate number of rings and fused-ring systems. PocketFlow was enriched in molecules with fewer rings and smaller fused-ring systems, consistent with its lower molecular weight and lower structural complexity. By contrast, MolCraft extended further toward larger fused-ring systems, reflecting a greater tendency to generate polycyclic structures. 3Fmol therefore occupied an intermediate structural regime, avoiding strong enrichment in either minimally cyclic molecules or highly fused polycyclic architectures. This balance is important when interpreting synthetic accessibility. PocketFlow achieved the lowest mean SAS, but this result likely reflects its preference for smaller and simpler molecules. MolCraft generated structurally more complex and fused molecules, accompanied by a higher mean SAS. 3Fmol maintained favorable synthetic accessibility while sampling molecules of moderate molecular size and ring complexity.

We further decomposed Stage 1 performance into the individual physicochemical and geometry-based criteria. 3Fmol achieved high pass rates across the evaluated molecular-property checks, including QED, SAS, molecular weight, logP, hydrogen-bond donor and acceptor counts, topological polar surface area, rotatable-bond count, and the overall drug-like pass rate. Notably, 3Fmol showed the highest drug-like pass rate (0.81), compared with 0.60 for Lingo3DMol, 0.75 for AnewOmni, 0.57 for MolCraft, and 0.59 for PocketFlow. These results indicate that the generated molecules generally remained within a balanced physicochemical range rather than satisfying individual criteria at the expense of others.

3Fmol also showed consistently strong performance across the PoseBusters molecular-geometry checks. Its pass rates were high for bond lengths (0.97), bond angles (0.99), internal steric clashes (0.99), and non-aromatic ring non-flatness (0.99), yielding the highest overall PoseBusters pass rate (0.95). Lingo3DMol showed reduced performance for several geometry-sensitive criteria. AnewOmni and MolCraft performed well in several individual checks but showed weaker performance for bond lengths and/or non-aromatic ring non-flatness. PocketFlow retained good performance for several physicochemical criteria but showed lower bond-length validity (0.79). Collectively, these results suggest that the higher Stage 1 retention of 3Fmol arises from broadly balanced physicochemical properties and consistent local molecular geometry.

**Figure 2.**
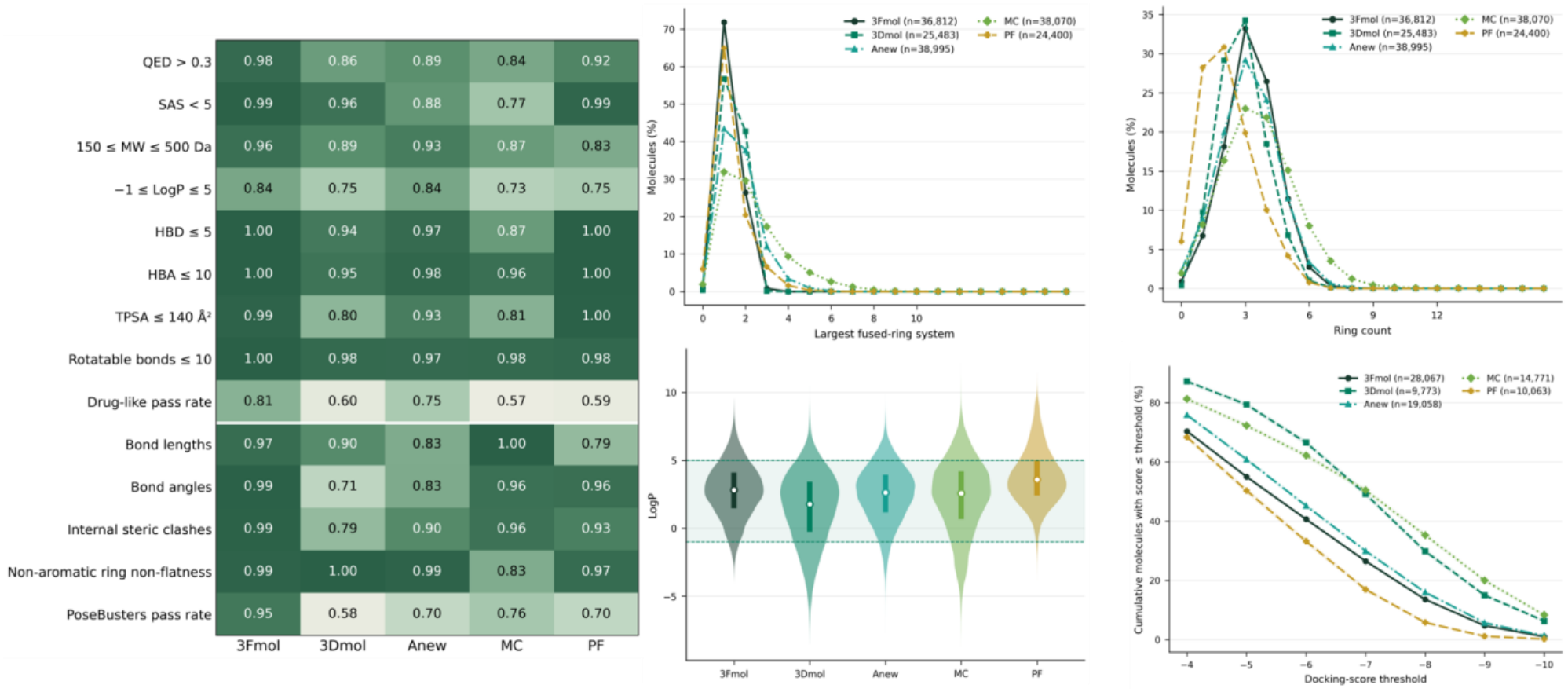
Comparative analysis of molecular properties and docking performance. Left, pass rates for physicochemical and geometric-quality criteria across generated molecules. Upper middle and right, distributions of largest fused-ring-system size and ring count, respectively. Lower middle, logP distributions. Lower right, fraction of molecules retained at progressively stricter min-in-place docking-score thresholds after passing the stage 1 filter. 3Fmol generally showed high compliance with molecular-quality criteria while maintaining favorable structural diversity and pocket-compatibility performance.

### 3.3 Pocket compatibility, pose fidelity, and target-level robustness

Having established that 3Fmol generates molecules with favorable physicochemical properties and valid geometries, we next assessed whether these advantages were retained in target binding pockets. We evaluated pocket compatibility using min-in-place docking, pose fidelity using redocking, and conformational plausibility using ligand strain energy.

3Fmol performed particularly well at the −4 kcal/mol and −6 kcal/mol docking-score thresholds. 50.6% of generated molecules achieved a min-in-place score below −4 kcal/mol, and 29.3% scored below −6. The baseline models retained smaller fractions at both thresholds. At the more stringent −8 threshold, the ranking was less consistent, and MolCraft achieved a higher passing fraction than 3Fmol. Thus, 3Fmol’s advantage lies primarily in producing a larger proportion of molecules within broadly favorable docking-score ranges. This is practically important because prospective utility depends on the yield of candidates that remain suitable after downstream structural evaluation. A favorable docking score alone does not establish that the generated binding geometry is stable or reproducible. We therefore evaluated pose fidelity by redocking. For 3Fmol, 13.8% of structures achieved a redocking RMSD below 2 Å and a min-in-place docking score < -4 kcal/mol, indicating that the docked ligand remained close to its originally generated pose. This provides a criterion complementary to the docking score by testing whether the proposed binding orientation corresponds to a reproducible local minimum within the target pocket. We subsequently evaluated ligand strain energy among molecules meeting the pocket-compatibility and pose-recovery criteria.

To assess target-specific bias, we examined the distribution of final candidates across individual targets, retaining only molecules with ligand strain energies below 10 kcal/mol. As shown in Figure S2, 3Fmol generated more than 100 candidates for 15 targets, compared with 13 for MolCraft, 10 for AnewOmni, 9 for Lingo3DMol, and none for PocketFlow. Across the eight target classes, 3Fmol exceeded this threshold in every class except ion channels, whereas the comparator models showed lower candidate yields across several classes. 3Fmol also produced fewer targets with fewer than 50 candidates (11) than Lingo3DMol (15) and AnewOmni (13). These results indicate that 3Fmol provides a more even yield of structurally plausible candidates across the evaluated targets and target classes, consistent with reduced target-specific bias.

These analyses show that model differences cannot be captured by a single molecular or docking metric. 3Fmol generates molecules across a chemically and structurally meaningful property range, maintains high local geometric validity, and retains a comparatively large fraction of candidates through protein-pocket evaluation. Its performance is therefore characterized by a balance among molecular quality, structural complexity, geometric plausibility, and pocket compatibility, rather than optimization of any one property in isolation. This profile is consistent with the design rationale of the force-field-augmented molecular representation. 3F-SMILES supplements conventional molecular syntax with atom-level force-field information that encodes local physicochemical environments. In combination with pocket conditioning and interaction-aware representations, this information incorporates both ligand-intrinsic and binding-site context during generation. These components may therefore help favor molecules that are compatible with molecular chemistry and the local protein environment.

### 3.4 Model application

In prospective use, 3Fmol can operate in two complementary ligand-knowledge regimes while remaining conditioned on an available target-pocket representation. For targets whose known ligands are not represented in the training data, a later fine-tuned checkpoint may be preferable. In this ligand-level generalization regime, the model must transfer protein–ligand interaction patterns learned from other targets or chemically related pockets to propose candidates compatible with the query pocket. Conversely, when related ligand–pocket examples are represented during training, 3Fmol operates in an interpolation regime and can exploit learned target-specific interaction patterns to generate close analogues and locally explore chemical space around known binding modes. Experimentally resolved ligand-bound structures can be used to define or evaluate the target pocket in either regime. In our analyses, the crystallographic ligand serves as a post hoc reference for pocket occupancy and interaction-pattern comparison.

To evaluate generalization beyond the training molecules, we examined 3Fmol-generated structures for all GPCR, ion-channel, and transporter targets represented in the DUD dataset, whose bound ligands were absent from the 3Fmol training set. We assessed whether the generated molecules could recover key interaction patterns observed in the corresponding experimentally resolved ligand-bound structures, including placement within the binding pocket and preservation of major polar and hydrophobic contacts. Across the three representative targets in Figure 3, the crystallographic ligands define the native binding-site interaction patterns. The 3Fmol-generated molecules shown in the second and third rows occupy the same pockets while adopting distinct chemical scaffolds. Their min-in-place docking scores range from −8.65 kcal/mol to −12.28 kcal/mol, their rigid-docking scores from −7.85 kcal/mol to −9.26 kcal/mol, and their strain energies from 0.82 to 3.82 kcal/mol. Thus, the generated candidates retain favorable pocket-placement scores and low conformational strain while recapitulating selected polar and hydrophobic interactions observed for the crystallographic ligands. These examples support the ability of 3Fmol to propose structurally plausible candidates for known pockets even when the reference ligand itself was not observed during training.

**Figure 3.**
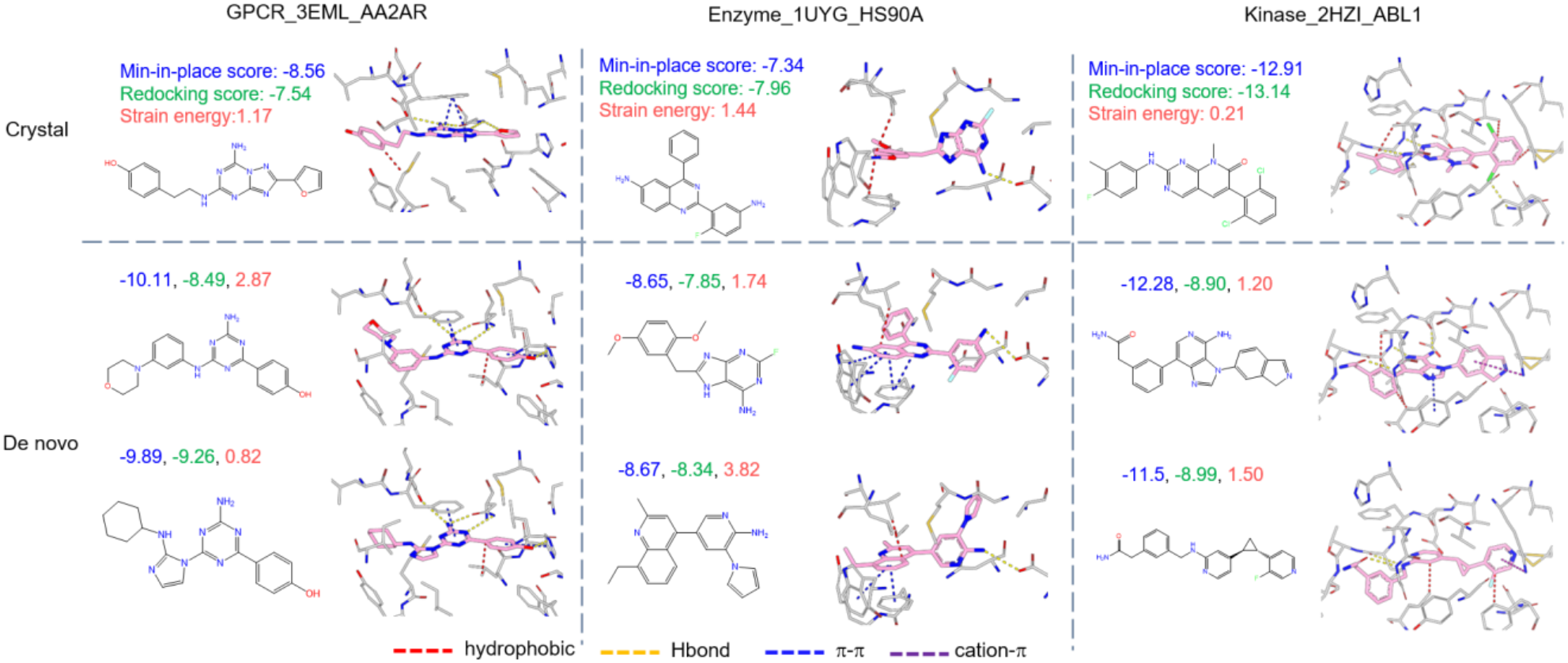
Generalization to crystallographic ligands absent from the training set. The top row shows reference crystal structures for three targets, whose bound ligands were excluded from 3Fmol training. The middle and bottom rows show representative 3Fmol-generated molecules for the same target pockets. Protein residues are shown as sticks, ligands as pink sticks, and selected protein–ligand polar contacts as dashed lines. Blue, green, and red values denote min-in-place docking score, redocking score, and ligand strain energy (kcal/mol), respectively.

In contrast, for the interpolative cases in Figure 4, 3Fmol generates candidates that more closely resemble the reference ligand chemotypes while maintaining their placement in the binding pocket. Across the displayed examples, the generated molecules preserve major scaffold features and selected interaction motifs of the known binders, consistent with the model having access to related ligand–pocket patterns during training. They also retain favorable min-in-place scores (from −10.19 to −12.33 kcal/mol), favorable rigid-docking scores (from −7.46 to −10.76 kcal/mol), and relatively low strain energies (1.36–6.01 kcal/mol).

**Figure 4.**
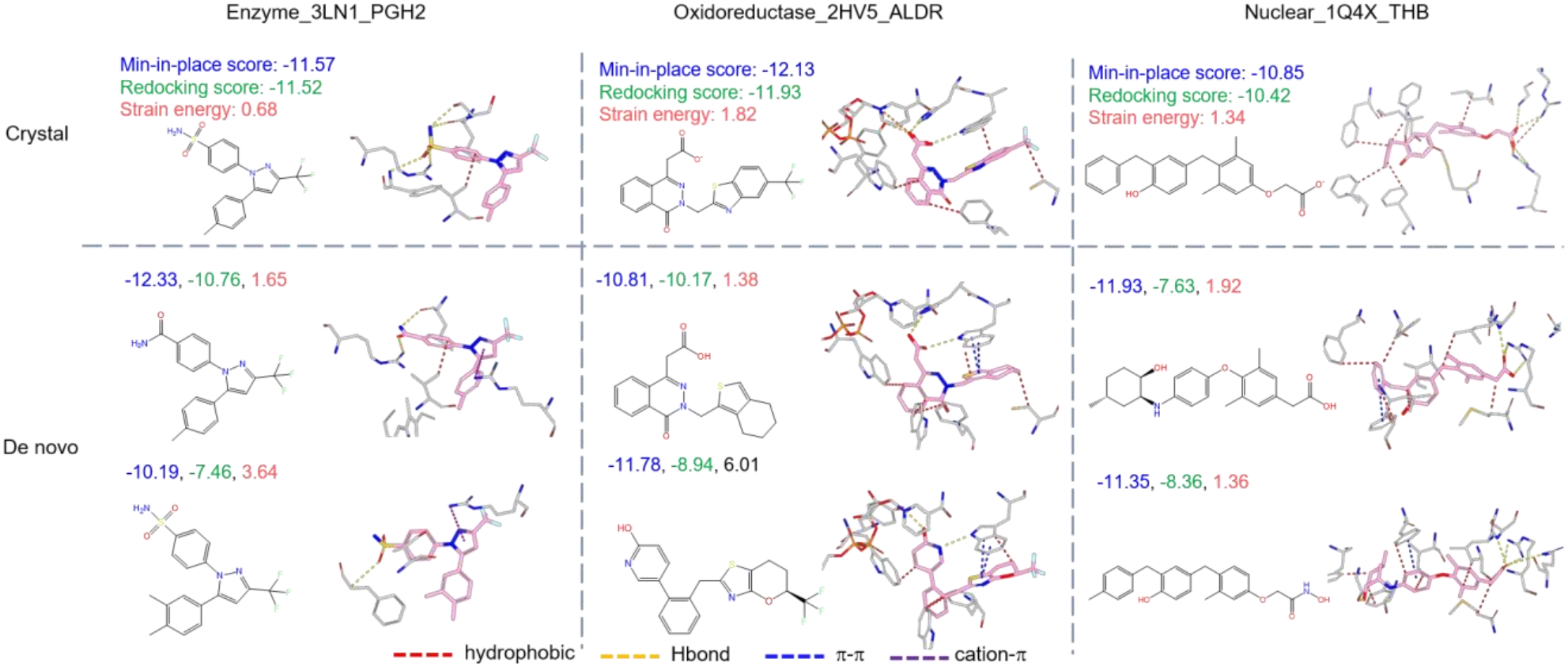
Representative 3Fmol-generated molecules for targets with related ligands represented in the training set. Protein residues are shown as sticks, generated ligands as pink sticks, and selected protein–ligand polar contacts as dashed lines. Blue, green, and red values denote min-in-place docking score, rigid-docking score, and ligand strain energy (kcal/mol), respectively.

From a practical drug discovery perspective, the AA2AR and PGH2 case studies illustrate two complementary applications of structure-based molecular generation. For AA2AR, previous structure-based virtual screening studies using the same receptor crystal structure (PDB ID: 3EML) have demonstrated that chemically distinct antagonists can be discovered by exploiting the structural and physicochemical features of the binding pocket ^24–26^. The ability of 3Fmol to generate alternative heterocyclic scaffolds while recapitulating selected interactions of the crystallographic ligand is therefore particularly relevant to scaffold hopping, where the challenge lies in preserving key intermolecular interactions despite substantial changes in molecular topology. Conversely, the PGH2 case illustrates the potential of 3Fmol to explore established chemical series. The benzene and sulfonamide group of celecoxib occupies a characteristic side pocket of PGH2, contributing to its selective inhibition and providing a well-established structural feature for inhibitor design ^27,28^. By retaining characteristic structural features of celecoxib while introducing modifications to the surrounding molecular framework, 3Fmol exhibits a generation behavior consistent with conventional medicinal chemistry strategies for lead optimization. Importantly, in both scenarios, the generated candidates maintain favorable docking scores and relatively low conformational strain, suggesting that chemical exploration does not necessarily come at the expense of structural plausibility. Although experimental validation is required to establish biological activity, these case studies highlight the potential utility of 3Fmol in both the discovery of alternative chemotypes and the exploration of established chemical series.

## 4. Limitation

Despite its promising computational performance, 3Fmol has several limitations. Molecular validity, pocket compatibility, docking scores, and strain-energy estimates are computational proxies and do not establish experimental binding affinity, selectivity, permeability, metabolic stability, or biological activity. Assessing whether generated candidates recover key interactions observed in experimentally resolved protein–ligand complexes can provide additional structural support, but biochemical, biophysical, and cellular assays are ultimately required to validate binding and function. 3Fmol performance also varies across targets. Although it provides broader target coverage than the comparison methods, the number of molecules passing the sequential filters differs substantially between binding pockets. Accordingly, a higher number of retained candidates does not necessarily imply superior molecular quality or a greater likelihood of experimental success. This heterogeneity may reflect target-specific differences in pocket geometry, physicochemical environment, available training data, or limitations of the docking and filtering workflow. Future work should identify the determinants of target-dependent performance and assess how they affect the quality, diversity, and experimental relevance of generated candidates.

## 5. Conclusion

In this study, we present 3Fmol, a structure-guided molecular generation framework based on 3F-SMILES that integrates force-field atom types, molecular topology, and protein-pocket conditioning to generate three-dimensional ligand candidates. Across the evaluated benchmarks, 3Fmol showed broad target coverage and a favorable balance of molecular validity, physicochemical quality, pocket compatibility, pose fidelity, and energetic plausibility. These results support 3F-SMILES as a useful molecular representation for connecting chemical syntax, local force-field environments, and structure-guided generation. By generating candidates beyond known active chemotypes while accounting for the binding-pocket environment, 3Fmol provides a complementary strategy for structure-based molecular design. Nevertheless, the reported computational metrics do not establish binding affinity, selectivity, or biological activity, and experimental validation remains necessary. Future work should evaluate generated compounds in relevant biochemical, biophysical, and cellular assays and further investigate the target-dependent factors that influence generation quality.

## Data availability

Viva Biotech provides a website version at https://aidd.vivabiotech.com/platforms/v-mantle/de-novo-design/3fmol-infer. A Model Context Protocol (MCP) is also available, where users are allowed to submit jobs via Large Language Models.

## Acknowledgements

The authors gratefully acknowledge Viva Biotech for providing the computational resources and infrastructure that supported model development, training and evaluation.

