## Supplementary material for "3Fmol: Force-Field-Fueled Molecular Language for Pocket-Conditioned 3D Ligand Generation": Figure S1 and S2

* Correspondence, Email: tiantianqyqy@gmail.com



© 2026 MARS, Viva Biotech (Shanghai) Limited. All rights reserved. Visit website at www.vivabiotech.com.

### 1. Additional figures and tables

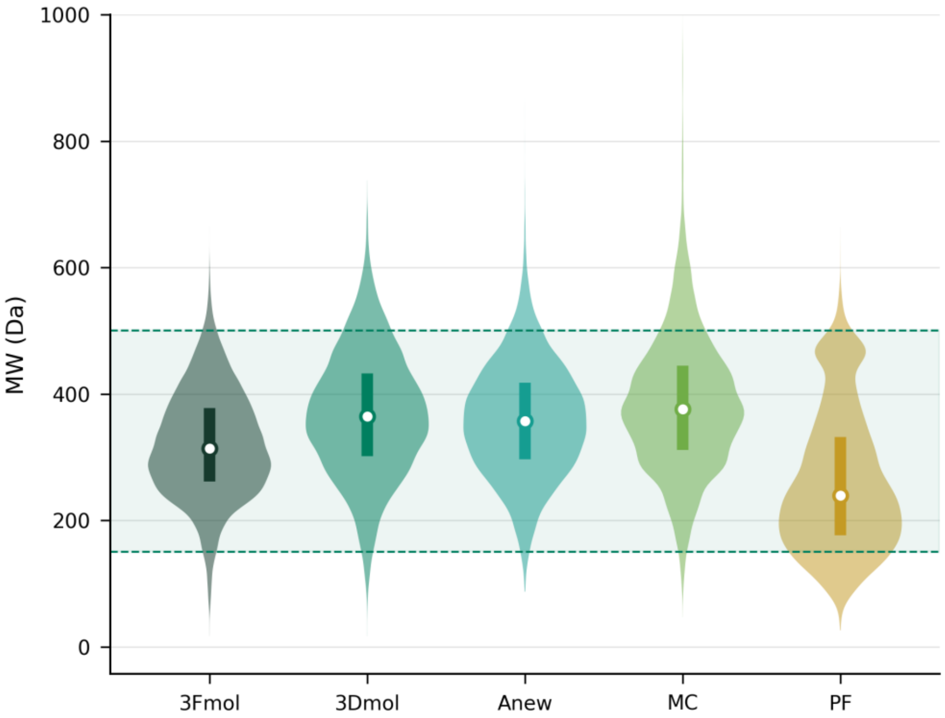


**Figure S1. Comparison of molecular weight distribution across 3Fmol, 3Dmol, Anew, MC, and PF.**


© 2026 MARS, Viva Biotech (Shanghai) Limited. All rights reserved. Visit website at www.vivabiotech.com.

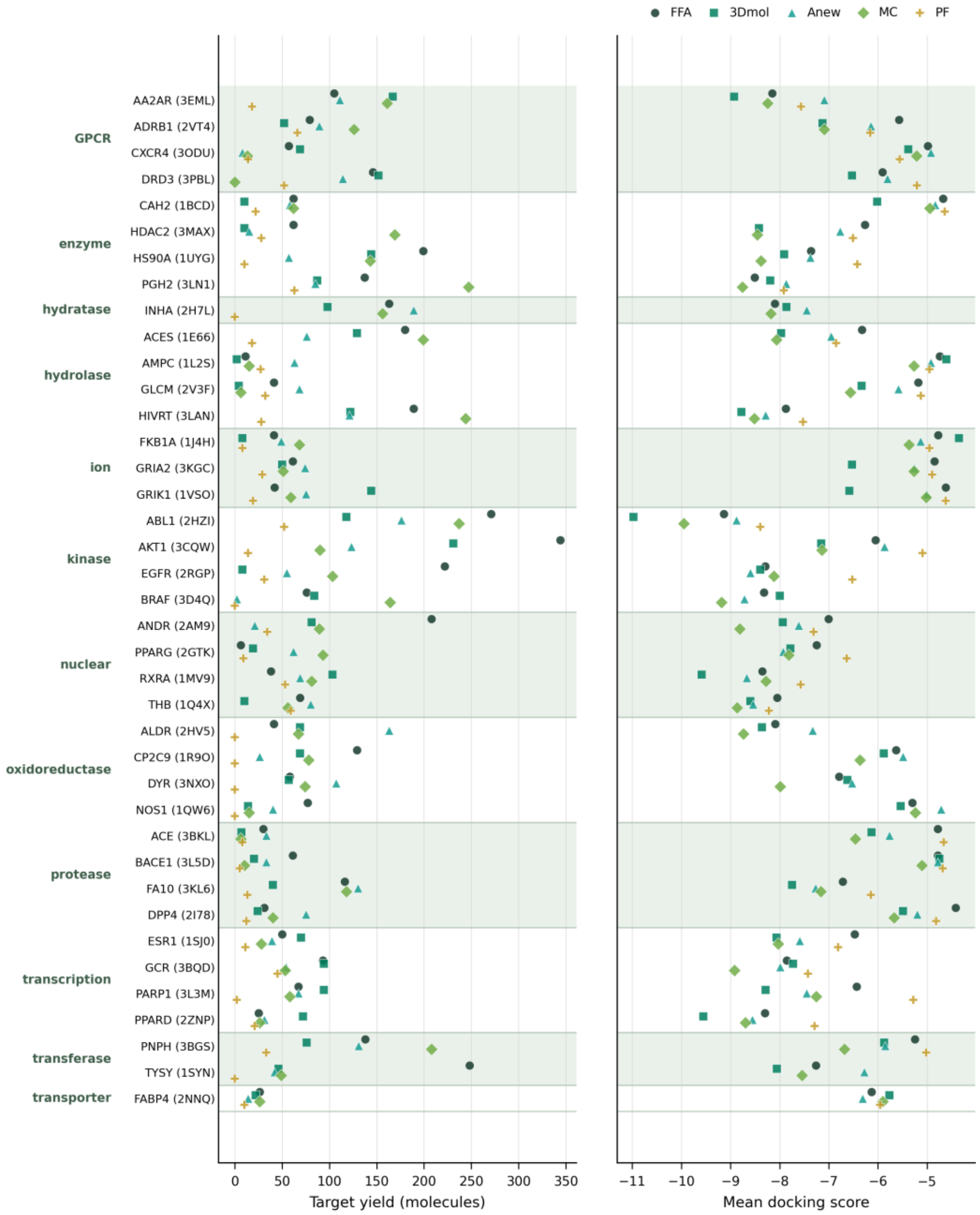



**Figure S2. Target-wise yield and docking performance of final generated candidates.** Candidates were filtered by ligand strain energy (<10 kcal/mol). Left, number of retained candidates for each target. Right, mean docking score of retained candidates. Colors and marker shapes denote generative models. Targets are grouped by protein class; shaded bands distinguish adjacent target classes.
